# An expansive graph-based pangenome of the fungal wheat pathogen *Zymoseptoria tritici*

**DOI:** 10.64898/2026.11.27.769675

**Authors:** Thomas Badet, Ophélie Gning, Daniel Croll

**Affiliations:** Laboratory of Evolutionary Genetics, Institute of Biology, University of Neuchâtel, Neuchâtel, Switzerland; Sorbonne University, CNRS, UMR7144 AD2M, ECOPHY, Roscoff Biological Station, 29680 Roscoff, France

**Keywords:** pangenome graph, fungal pathogen, genome-wide association mapping

## Abstract

Rapid adaptation in microbial pathogens is often driven by expansive pangenomes, where large portions of the genome exhibit presence-absence variation. However, fully capturing this genetic diversity remains a major bottleneck in studying emerging pathogen traits. Here, we present a graph-based pangenome for *Zymoseptoria tritici*, a major fungal pathogen of wheat. We constructed the pangenome using chromosome-level assemblies of 27 globally sampled isolates, resulting in a sequence space of 237 Mb, nearly six times larger than the current reference genome. Remarkably, approximately 60% of the graph consists of unique transposable element insertions, underscoring their central role in genome evolution. We further demonstrate that this graph-based framework enables genome-wide association studies of key life-history traits, including fungicide resistance and host infection. This work introduces the first graph-based pangenome of a highly diverse fungal pathogen, providing a powerful resource for uncovering the genetic basis of adaptation.

## Introduction

Microbial species often exhibit extensive functional diversity through gene presence-absence variation (McInerney et al. 2017). The concept of a pangenome was first introduced to describe the full set of genes present in *Streptococcus agalactiae*, defining a gene-based pangenome. However, pangenomes can also be defined at the sequence level, encompassing all nonredundant DNA sequences within a species (Tettelin et al. 2005; Badet and Croll 2020). In both cases, the pangenome framework acknowledges that a single genome sequence often fails to capture the full extent of genomic variation within a species. At one end of the spectrum, species like *Prochlorococcus marinus* have highly open pangenomes, with core genes—those found in all individuals—constituting only ∼5% of the total gene set (Tettelin et al. 2008). In such species, each newly sequenced genome contributes a substantial number of previously unobserved genes, leading to continual expansion of the pangenome. In contrast, *Mycobacterium tuberculosis* has a nearly closed pangenome, where core genes represent ∼96% of the total gene set, and only a few genomes are sufficient to capture most of the genetic diversity (The Mycobacterium tuberculosis complex pangenome is small and shaped by sub-lineage-specific regions of difference 2025). Pangenome architecture is closely linked to species genetic diversity, evolutionary potential, and ecological niche. Factors such as geographical distribution and lifestyle strongly influence pangenome size (Badet and Croll 2020), with microbial pathogens often displaying large, open pangenomes due to their wide distribution, large population sizes, and frequent genetic exchanges (Cummins et al. 2022; Dewar et al. 2024). Despite this, many studies on pathogen population dynamics still rely on single reference genomes, which provide only a limited view of species-wide diversity.

Open pangenomes are particularly prevalent among fungal pathogens (Perrier and Barber 2024; Sauters and Rokas 2025). Their rapid expansion is thought to accelerate adaptation to hosts and environments, complicating efforts to develop durable disease control strategies (Chown et al. 2026). In *Aspergillus fumigatus*, clinical isolates exhibit extensive gene presence-absence variation (PAV), and a higher proportion of accessory genes compared to environmental isolates, particularly at virulence-related loci (Barber et al. 2021). In plant pathogens, lineage-specific gene repertoire variation is often associated with host specialization and pathotype differentiation. For example, formae speciales of *Blumeria graminis* show lineage-specific copy-number variation and distinct secretomes, while *Pyricularia oryzae* lineages display PAV in candidate effector genes that mediate host interactions (Frantzeskakis et al. 2018; Latorre et al. 2020). Gene content variation has also been linked to fungicide resistance, as seen in alterations of the altSDHC locus (Steinhauer et al. 2019; Puccetti et al. 2026). The reliance on single reference genomes significantly limits the identification of genetic determinants underlying pathogen adaptation, highlighting the need for a more comprehensive representation of species-wide genomic diversity.

Leveraging the natural genomic diversity of pathogens has yielded significant insights into the genetic basis of pathogenicity. Genome-wide association studies (GWAS) using hundreds of isolates have identified loci associated with pathogenicity and fungicide resistance (Hartmann et al. 2017; Puccetti et al. 2026). However, most GWAS rely on single-nucleotide variants (SNVs) identified relative to a single reference genome, which may fail to capture the full range of structural and presence-absence variation. Recent studies demonstrate that including multiple reference genomes in GWAS increases the number of detected associations, emphasizing the power of pangenomes in association studies (Dutta et al. 2023; Després et al. 2024). Reference-free approaches, such as *k*-mer-based GWAS, have been shown to explain a greater proportion of phenotypic variation and uncover loci undetectable by reference-based methods (Gupta 2021; Tsushima et al. 2025; Puccetti et al. 2026). However, one major challenge of reference-free approaches is the difficulty in precisely mapping *k*-mers to specific genomic loci, which complicates downstream functional validation (Lemay et al. 2023; Sommer et al. 2023).

Graph-based pangenomes have recently emerged as a powerful approach to capture complex intraspecific genomic diversity (Sirén et al. 2021). Pangenome graphs allow for the integration of multiple genome assemblies into a single, comprehensive structure, enabling more accurate and exhaustive representation of genomic diversity, including complex structural variation. In filamentous plant pathogens, pangenome graphs provide high-resolution insights into species-wide genomic diversity, offering a robust framework for studying evolutionary dynamics and adaptation (Skiadas et al. 2024; Van Westerhoven et al. 2024). Pangenome graphs have been successfully applied for the identification of genetic variants underlying agronomically important traits in crop species, illustrating their utility in bypassing reference bias in association studies (Vaughn et al. 2022; Zhu et al. 2025).

We previously described a 19-isolate *Z. tritici* pangenome (Badet et al. 2020), spanning the global distribution range of the pathogen. The species harbors an open pangenome meaning that sampling additional genomes substantially expands the catalog of protein-coding genes for the species. Here, we filled additional geographic gaps in Europe and integrated existing reference-quality assemblies for the species. The 27-isolate pangenome was then used to build the first graph-based *Z. tritici* pangenome showing that ∼8.4% of the sequence space is conserved within the species. The pangenome graph variation is dominated by transposable element sequences accounting for ∼68% of the graph structure. Noticeably, the graph structure resolves a large chromosomal rearrangement on accessory chromosome 14 with 8/27 isolates showing a >250 kb deletion associated with the mobilization of a *Starship* transposable element. Finally, association mapping using the pangenome graph recovered most of the loci found with the single reference genome and revealed additional candidate loci underlying pathogenicity and fungicide resistance, often tagged by indels and structural variants. Our findings highlight the power of graph-based sequence representations in highly dynamic fungal genomes.

## Results

### A 27-isolate pangenome based on chromosome-level assemblies

To increase the representativity of the highly diverse European population in *Z. tritici*’s pangenome, we sequenced and assembled the genome of four new isolates sampled in Germany, Czech Republic, Switzerland and France using PacBio HiFi reads. Assemblies included a total of 18 to 21 chromosomes for a total genome size ranging from 38,478,217 to 40,209,824 bp. We additionally included 3 Australian and a European genome recently assembled using long-reads sequencing to build a high quality 27-isolate pangenome for the species (Feurtey et al. 2020; Table S1; Wang et al. 2021). Using 331 transposable element (TE) consensus sequences recently generated for the species (Baril and Croll 2023), we identify between 4,941 - 6,655 annotated TE copies across the 27 genome assemblies, aggregating into 6.6 - 10.5 Mb of total sequence (Figure 1A). To define the pangenome based on protein homology, we aggregated the 326,211 annotated proteins into a total of 16,471 unique orthogroups, among which 8,345 are present across all 27 isolates (*i.e* ∼ 50.7% of *core* orthogroups, Figure 1B). Using pairwise synteny across the 13 core chromosomes of the species, we find that *indels* are the prevalent form of structural variation, even though they only affect between 206,784 - 306,568 bp (in 08STCZ015 and I93 isolates, respectively; Figure 1C, S1 and Table S2). Importantly, we find that the cumulative length of unaligned sequences can reach near 10% of the genome assembly, highlighting the importance of capturing genomic diversity as a pangenome (∼3.7 Mb in 3D7 and WAI321, Figure 1C). We also find that the cumulative TE length correlates with the cumulative variant length, consistent with TEs being involved in promoting structural rearrangements (R² = 0.467, *p* = 1.2e-4, Figure 1D). An extreme example of TE-associated major chromosomal variation is found on chromosome 14 with the segregation of a >300 kb indel overlapping a predicted *Starship* element and a 2.6-fold chromosome size variation (303 to 782 kb among the 20 isolates carrying chromosome 14) in the species (Figure 1E).

**Figure 1.**
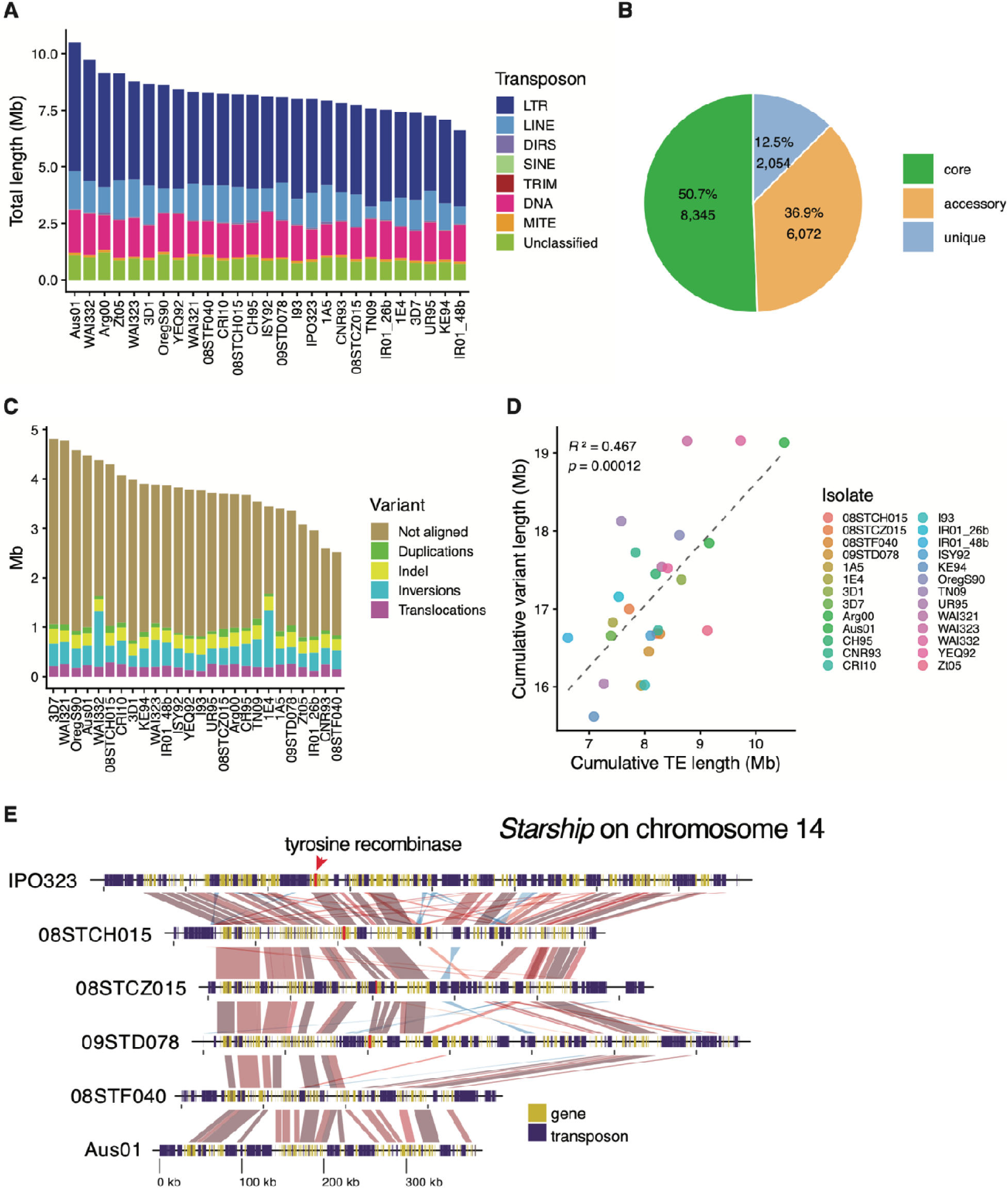
A. Cumulative length (Mb) of sequences annotated as transposable elements (TEs) in each of the 27 genome assemblies, by TE order. B. Protein homology-based pangenome: number and percentage of orthogroups present in all 27 assemblies (core), in 2 to 26 assemblies (accessory) or in a single assembly (unique). C. Cumulative length (Mb) of structural variants identified with SyRI on the 13 core chromosomes of each assembly relative to the IPO323 reference. D. Correlation between the cumulative length of TEs and the cumulative length of non-syntenic sequence identified with SyRI (including highly diverged regions) across 26 genome assemblies; the dashed line shows the linear regression. E. Synteny among IPO323, 08STCH015, 08STCZ015, 09STD078, 08STF040 and Aus01 across a chromosome 14 region carrying a *Starship* element. Genes are shown in yellow and transposable elements in blue; the red arrowhead marks the tyrosine recombinase gene.

### Pangenome graph captures genome complexity

To compile sequence variation among all 27 genome assemblies, we construct a sequence-based pangenome graph based on a minigraph-cactus pipeline (see Methods). The graph directly encodes into a single dataset information relative to sequence presence / absence, relative synteny and other forms of structural variation. The resulting full pangenome graph is ∼237 Mb large, and counts 9,042,530 nodes for 12,316,548 edges, 521 paths and 103,518,151 steps (Figure 2A). Removing stretches of sequences larger than 10kb not aligned together with nodes that present no edge on each side, or are not on the reference path so that each chromosome only has two tips in the graph (clipped graph) has only a minor effect of the overall graph complexity but yields a substantially smaller pangenome (*i.e.* 197 Mb, Figure 2A). We find that after initiating the pangenome with the IPO323 reference assembly, each new genome assembly results in the net addition of between 5.8 and 10.0 new Mb to the full pangenome graph (4.4 to 8.3 Mb for the clipped graph; Figure 2B). Although the addition of new sequences at each step of the graph augmentation does not reach saturation, we find that fewer new nodes are added along the process, suggesting that the 27 genome assemblies recapitulate most of the genomic complexity present in the species (Figure 2C).

**Figure 2.**
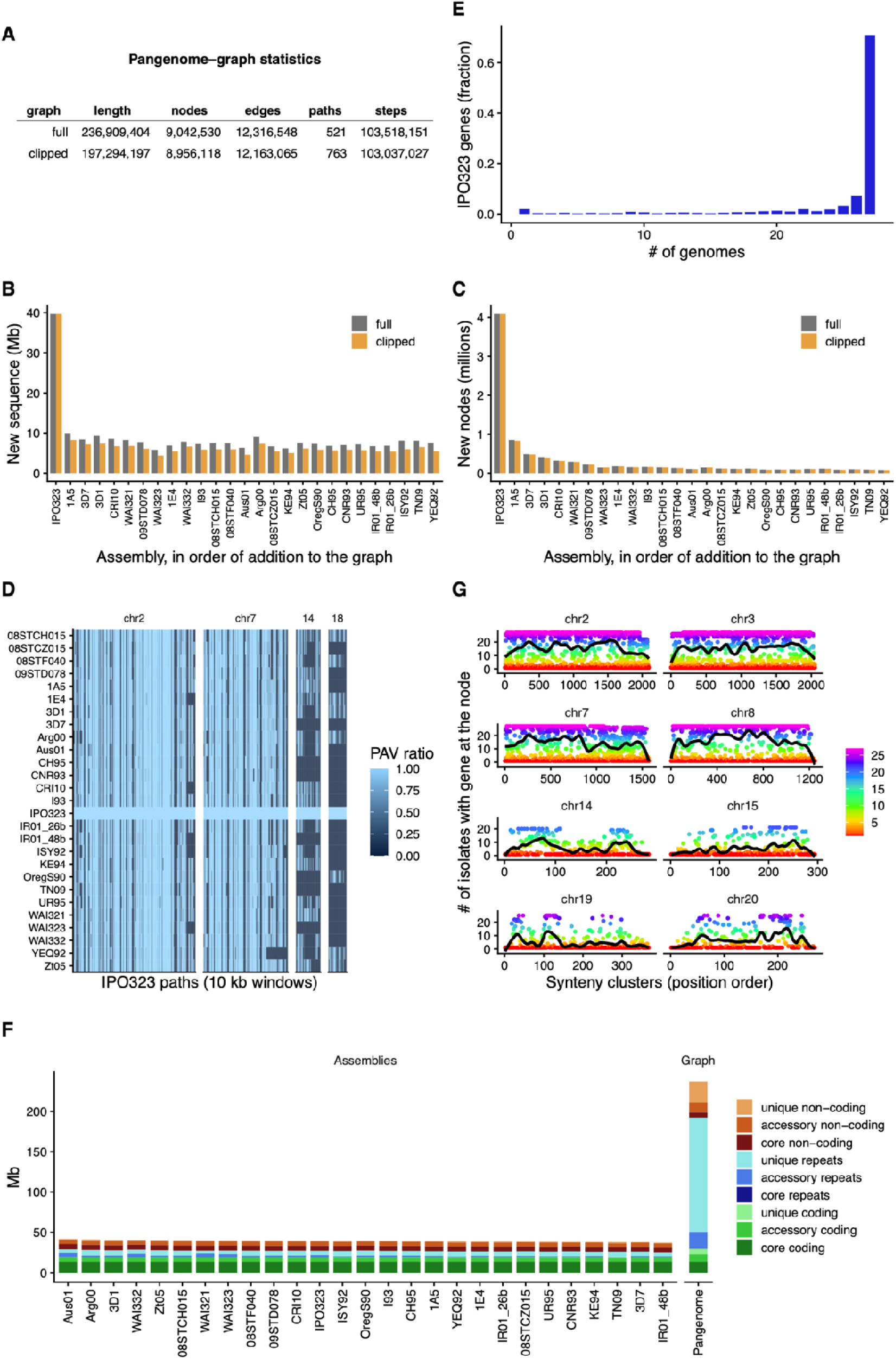
A. Summary statistics of the full and clipped pangenome graphs built from the 27 genome assemblies (odgi stats). B. Length (Mb) of new sequence added to the full and clipped graphs with each additional genome assembly, in the order in which minigraph added them to the graph (IPO323 first, then by increasing Mash distance to IPO323). C. Number of new nodes (millions) added to the full and clipped graphs with each additional genome assembly. D. Presence/absence (PAV) ratio of each genome assembly in 10 kb windows along the IPO323 paths of chromosomes 2, 7, 14 and 18 in the full graph. E. Proportion of IPO323 annotated genes found in 1 to 27 genome assemblies based on the pangenome graph (presence/absence ratio of at least 0.5 over the gene). F. Length (Mb) of core (present in all 27 assemblies), accessory (2 to 26 assemblies) and unique (one assembly) sequence in each assembly (left) and in the whole graph (right), partitioned into coding, repeat and non-coding sequence. G. Number of isolates carrying a gene at the same graph position (40% node overlap) for synteny clusters, ordered by position, on four core (2, 3, 7, 8) and four accessory (14, 15, 19, 20) chromosomes; black lines show the smoothed trend.

Analysis of node coverage along the sequence-based pangenome reveals that 74% of the pangenome graph length is attributed to unique sequences (*i.e* 174.4 Mb present in one genome assembly only, Figure 2F). Coding sequences represent ∼12.7% of the graph pangenome, while TEs account for ∼68.5% (Figure 2F, Figure S2A). Most of the core sequence (67.4%) is attributed to annotated genes (Figure 2F, Figure S2A). Non-coding together with repeated sequences account for slightly more than half of each genome assembly (50.3 to 53.9%) (Figure 2F, Figure S2A). Noticeably, we find that ∼2.7% of the pangenome are conserved (core) non-coding sequences that might underlie important regulatory elements (Figure 2F). At the isolate level, unique sequences represent between 9.5 and 21.3% of the total assembly (for WAI321 and TN09 assemblies respectively), while core sequences account for 47.8% to 53.7% of the assemblies (Aus01 and IR01_48b respectively) (Figure S2B).

Using the resulting graph to compute the relative coverage along 10 kb sliding windows using the IPO323 path as reference, we recover relative synteny across all isolates and presence / absence of accessory chromosomes (Figure 2D). Noticeably, relative coverage identifies the presence / absence of a ∼68-kb *Starship* element on chromosome 7 (Figure 2D, Tralamazza et al. 2024). Relative coverage also shows that YEQ92 lacks the terminal ∼0.7 Mb of chromosome 7 (IPO323 chromosome 7 from 1.96 Mb to the telomere). The deletion was confirmed by mapping raw YEQ92 PacBio reads to the IPO323 reference genome (coverage of 0x compared to 84x genome-wide) (Figure 2D). Similarly, the graph captures 13 structural variants larger than 100 kb relative to IPO323: 10 insertions, two deletions (including the 115 to 353 kb deletion on chromosome 14 carried by 15 isolates) and a 758-kb inversion on chromosome 1 in WAI332 (Figure S3). Using the coverage for lifting the gene annotations from the IPO323 reference to the 26 other assemblies, we built a matrix of gene presence / absence based on synteny along the pangenome graph alone (see Methods). The method reveals that ∼ 70.9% of IPO323 annotated genes are present (presence/absence ratio of at least 0.5 over the gene) in all 26 other assemblies, recapitulating what is known for *Z. tritici* open pangenome (Figure 2E). We next define orthologous relationship for all annotated genes in the individual assemblies based on the position of the coding sequences and their relative coverage along nodes in the graph. Using information on the graph synteny and a clustering threshold of 40% sequence overlap we find that ∼33% are conserved across all 27 assemblies and ∼29% are unique to one isolate, suggesting recurrent synteny breaks of otherwise homologous proteins (Figure 2G). Such synteny-based single-copy orthogroups provide a robust framework to study the evolution of coding sequences.

### Impact of using a graph-based approach for association mapping

Given the extent of accessory variation captured by the 27-isolate pangenome graph, we further investigate its power to map and genotype variation in a 145 isolates population panel spanning the species geographical distribution (Dutta et al. 2021). Mapping paired-end short reads to the full pangenome graph and calling variants against all paths yielded 48.9 million records per isolate (one per snarl and reference path), of which 41.8 to 45.3 million were genotyped (21.4 million for one low-coverage isolate), for an average genotyping rate of 0.90 (Figure S4A). In total, we find a median of 1.4-fold more non-reference variants per isolate with the graph than using the single IPO323 reference (range 1.2 to 1.9 excluding a low-coverage isolate, counting each snarl once; Figure S4B). This is compounded by difficulties to identify the correct chromosomal sequence. We next use the 1.32 million bi-allelic variants with a minor allele frequency of at least 5% and at most 20% missing genotypes (one record per snarl; 1.11 to 1.12 million of them passed the call-rate filter of GEMMA and were tested; Figure 3A) to perform genome-wide association mapping of 28 measures of pathogenicity and azole resistance across the 145 isolates as previously used in benchmarking variant discovery approaches (Dutta et al. 2023). Applying a linear mixed model with the relatedness matrix as co-factor, we identify 739 variants in 178 peaks that associate with 14 traits (5% Bonferroni threshold; 4 azole resistance traits and 10 reproduction-associated traits; Figure 3B). Associated loci include 71 indels, 137 MNPs and 531 SNPs distributed along all 13 core chromosomes and the accessory chromosome 16 of IPO323; 50 associated variants lie on snarls that the IPO323 path does not traverse and are placed on the paths of other assemblies. Results using a single reference for variant discovery and association mapping identified 719 variants in 195 peaks associated with 16 traits (12 pathogenicity and 4 azole resistance traits; Figure 3B). Note that for 2 pathogenicity traits (1204-Virulence and Runal-Reproduction), we find significant associations only with the single-reference framework (Figure 3B; Table S3).

**Figure 3.**
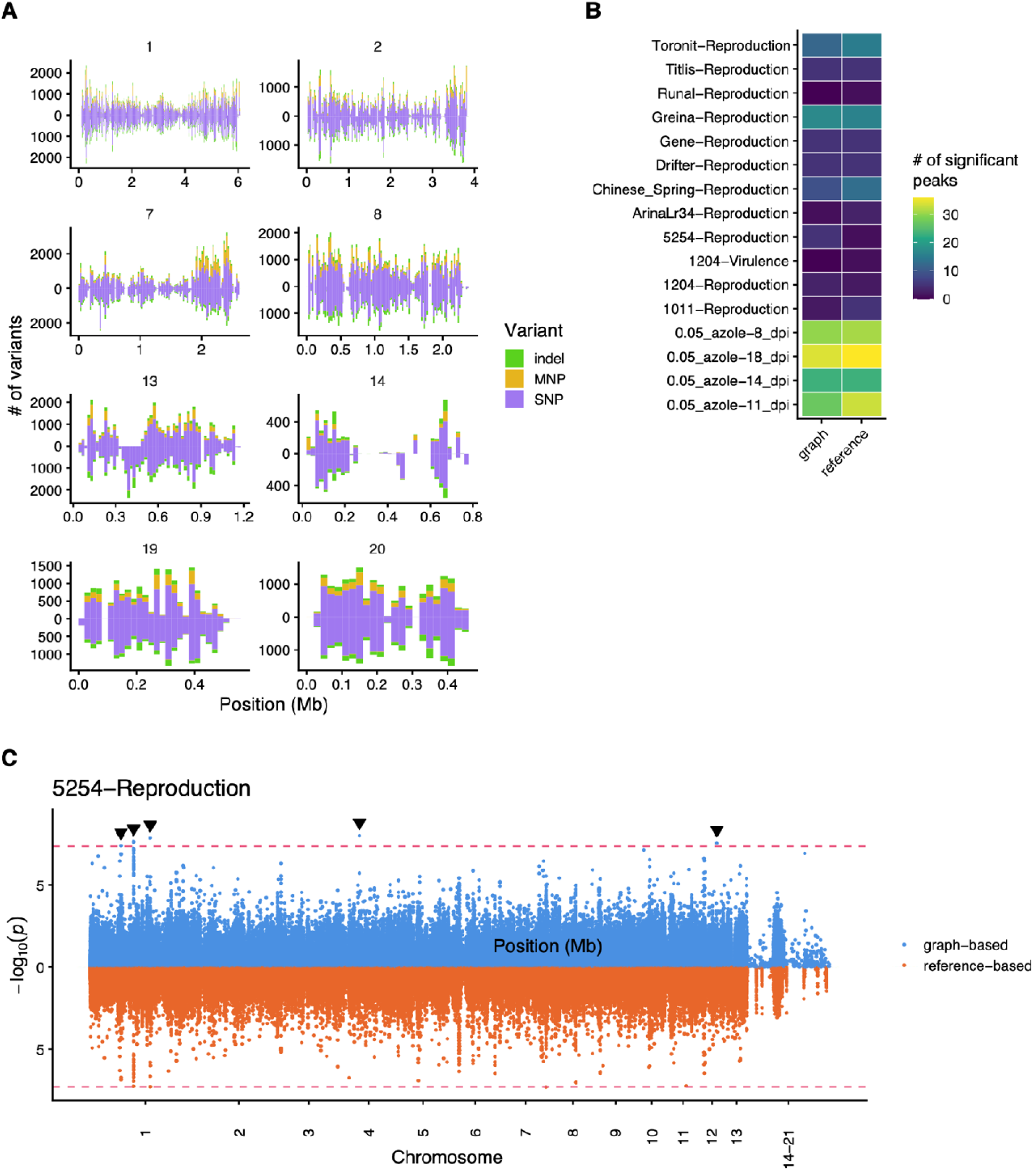
A. Variant density along five core (1, 2, 7, 8, 13) and three accessory (14, 19, 20) IPO323 chromosomes in the 145-isolate population (bi-allelic variants with a minor allele frequency of at least 5% and at most 20% missing genotypes), by variant type (indel, MNP, SNP). Upper panels show variants genotyped with the 27-assembly pangenome graph; lower (mirrored) panels show variants genotyped with the IPO323 assembly as single reference. B. Number of significant association peaks per trait for reproduction, virulence and azole-resistance traits, using graph-based variants (graph) or variants called against the IPO323 reference (reference). C. Manhattan plot of associations with 5254-Reproduction using graph-based (top) and reference-based (bottom) variants on IPO323 chromosomes. Dashed lines show the Bonferroni threshold; arrowheads mark the lead variants of the five peaks detected with the graph only (Table S3).

To identify associations that require the graph, we compared each peak with the evidence of the other approach at the same locus (Figure 3C for 5254-Reproduction, Figure S5; Table S3). Of the 178 graph peaks, 141 were also detected with the single reference and coincide with a single-reference peak of the same trait (within 10 kb), including 10 peaks on the path of other assemblies but for which the flanking sequences could be anchored at a single-reference peak of the same trait. A total of 15 peaks showed a sub-threshold single-reference signal (*p* < 1e-5 within 10 kb) and 22 had no single-reference support. For 21 of these 22 peaks, no single-reference variant was in strong linkage disequilibrium with the top-associated locus (*r*² ≥ 0.8). Graph-specific top-associated variants were more often multi-nucleotide polymorphisms, indels or structural variants (12 of 22, compared to 42 of 141 for shared peaks), including a 3.75-kb indel associated with azole resistance (chromosome 3 of 08STCH015). Conversely, 31 of the 195 single-reference peaks had no support from the graph and 30 showed only a sub-threshold graph signal. To distinguish variants that failed the Bonferroni threshold from variants missing in the graph, we traced each single-reference lead variant through the graph-based genotyping (Table S3). Of the 31 peaks without graph support, only 4 lead variants were tested with the graph and failed the threshold. For 15, the variant was genotyped with the graph but excluded by the missing genotype filters, for 7 the position lay within a graph variant with different alleles (multi-nucleotide polymorphism, indel or structural variant), and 5 lead variants, all low-frequency SNPs, were absent from the graph because none of the 27 assemblies carries an alternative allele at that position. In contrast, the 30 sub-threshold peaks mostly failed the threshold: 14 lead variants were tested with the graph, with nearly identical genotypes in both call sets (median *r*² = 1.0) but graph p-values above the threshold (median p = 3.3e-7), and 7 were tagged by an overlapping graph variant (*r*² ≥ 0.8). Peaks specific to either approach mostly consisted of a single low-frequency variant (median minor allele frequency of 0.06 and 0.08, respectively) explaining less phenotypic variance than shared peaks. Finally, the proportion of phenotypic variance explained by genome-wide relatedness was nearly identical with graph-based and single-reference variants (median absolute difference of 0.01; Figure S5D, Table S4), with medians of 0.43 to 0.46 for virulence traits, 0.77 to 0.80 for reproduction traits and estimates at the upper bound for azole resistance traits.

## Discussion

Reference genomes often fail to capture the full extent of intraspecies genetic diversity, particularly in highly dynamic genomes shaped by structural variation. Here, we present the first whole-genome alignment graph for *Zymoseptoria tritici*, a major fungal pathogen of wheat, constructed from 27 high-quality genome assemblies. This sequence-based pangenome provides a comprehensive representation of the species’ genetic diversity, capturing extensive structural rearrangements, in particular variation mediated by TEs such as large *Starship* elements (Gluck-Thaler et al. 2022; Tralamazza et al. 2024). We show that ∼60% of the sequences in the graph correspond to unique TE insertions, underscoring their significant role in shaping the *Z. tritici* genome. Furthermore, unique TE insertions are among the youngest insertions (Figure S6), highlighting their potentially significant consequences for investigating active TEs. By defining synteny-based orthologous relationships across all annotated genes, we find substantial discrepancies in gene predictions among assemblies, revealing the limitations of single-reference annotations. Using this pangenome as a framework to genotype natural populations, we demonstrate that it captures more non-reference variation per isolate than the single IPO323 reference and recovers most reference-based associations, while adding candidate loci tagged by variants absent from the reference-based call set.

The adoption of pangenome graphs has transformed our understanding of structural variation in eukaryotes. In plants, integrating wild and cultivated species has provided key insights into crop domestication, genome evolution, and agronomic traits (Gao et al. 2019; Tang et al. 2022). Pangenome graphs have enabled genome-wide association studies (GWAS) in crops such as rice, tomato, and potato, linking non-coding structural variation to gene expression and metabolic traits (Qin et al. 2021; Tang et al. 2022; Zhou et al. 2022). In melon, a multi-reference variation graph successfully identified disease resistance loci, demonstrating the utility of such approaches for breeding applications (Vaughn et al. 2022). While plant genomes are large and structurally complex, their filamentous pathogens often harbor smaller but highly dynamic genomes with open pangenomes, characterized by high plasticity, presence-absence variation, and accessory chromosomes (Badet and Croll 2020). Recent studies have shown that pangenome graphs can effectively resolve these complex genetic variations in filamentous microbial pathogens, capturing features such as copy number variation and mobile genetic elements critical for pathogenicity (Skiadas et al. 2024; Van Westerhoven et al. 2024). In this study, we demonstrate that a multi-reference pangenome graph provides an accurate and comprehensive representation of *Z. tritici* genome diversity, enabling the discovery of previously hidden structural variants. Our findings establish a robust foundation for future research into the evolutionary dynamics of fungal pathogens and reinforce the broader potential of pangenome graphs in comparative and functional genomics. As the field advances, integrating life-history data and map variation onto pangenome graphs will further enhance our understanding of genome evolution, adaptation, and host-pathogen interactions.

## Methods

### Growth of Zymoseptoria tritici isolates

The different isolates of *Zymoseptoria tritici* were grown on Petri dishes containing yeast malt agar (YMA) for seven days at 18 °C in complete darkness. The spores were collected by gently scraping them off the surface of the plates and then transferred into 2 mL microcentrifuge tubes. Three stainless steel beads (1 of 5 mm and 2 of 3 mm in diameter) were added to each tube containing the spore pellet.

### High molecular weight DNA extraction and sequencing

Spore samples were flash-frozen in liquid nitrogen and ground using a pre-cooled TissueLyser II (Qiagen) at −80 °C in two 45-second cycles at 30 Hz. DNA extraction involved adding 800 μL of preheated lysis buffer (100 mM Tris-HCl pH 8, 10 mM EDTA pH 8, 1 M NaCl, 1% SDS) and 2 μL of proteinase K (20 mg/mL, Fisher Scientific), followed by incubation at 55 °C for 30 minutes with manual mixing. Protein and polysaccharide precipitation were achieved by adding 270 μL of 5 M potassium acetate, incubating on ice for 10 minutes, and centrifuging at 5000 g for 10 minutes at 4 °C. The supernatant was split, treated with 4 μL RNAse A (25 mg/mL, Omega BIO-TEK) at 37 °C for 30 minutes, and DNA was precipitated using 1/10 volume of 3 M sodium acetate and 2 volumes of 100% ethanol. DNA pellets were washed twice with 70% ethanol and air-dried for 30 minutes before being dissolved in sterile MilliQ water at 4 °C overnight. DNA concentration and quality were assessed using a Qubit 4 Fluorometer with the Qubit 1x dsDNA High Sensitivity Assay Kit and a NanoDrop ND-2000 spectrophotometer to confirm purity (260/280 and 260/230 ratios). For each isolate, SMRTbell libraries were prepared using between 60 and 140 μg of high-molecular-weight DNA. Sequencing was performed following the Circular Consensus Sequencing workflow in SMRT Link on a Sequel II instrument at BMKGENE in Germany.

### Genome assembly

The resulting PacBio HiFi reads in *fastq* format were assembled with the *canu* software (v2.2, Koren et al. 2017) using an estimated genome size of 40 megabases (genomeSize=40m and -pacbio-hifi options). The canu assemblies were chromosome-level scaffolded with the *ragout* (v2.3, Kolmogorov et al. 2018) software using the GCA_000219625.1 (IPO323 isolate) assembly as reference for solid scaffolding (--solid-scaffolds).

### Structural variation identification

We called structural variants using the 13 core chromosomes (1 to 13) of the reference isolate IPO323. For that we first mapped the 13 core chromosomes of the 26 other genome assemblies against IPO323 using minimap2 v2.29-r1283 (Li 2018) using the long assembly-to-reference preset with a sequence divergence estimate of 5% (minimap2 -t 12 -ax asm5 --eqx). Each resulting SAM alignment was then provided to syri v1.7.0 (Goel et al. 2019) for the identification of structural variants. For each assembly, the total number of variants and their cumulative length was retrieved from the syri summary output files. For visualization, copy gains were considered as duplications, copy losses as deletions, and both insertions and deletions were grouped into *indel* so that structural variants are grouped as “Indel”, “Translocations”, “Duplications (query)”, “Not aligned (query)” and “Inversions”.

### Gene annotation

The resulting ragout assemblies were further used for gene annotation using intron hints from transcript and protein evidence. Briefly, single-end RNA-seq reads generated upon minimal media condition for 14 *Z. tritici* isolates were trimmed with trimmomatic (v0.39, single-end mode, ILLUMINACLIP:TruSeq3-SE.fa:2:30:10 LEADING:10 TRAILING:10 SLIDINGWINDOW:5:10 MINLEN:50) and were mapped to each of the four ragout assemblies using hisat2 with the --rna-strandness R option (v2.2.1, Kim et al. 2019). For each of the four assemblies, the 14 resulting alignments were then merged into a single bam file using the *samtools merge* tools (v1.18, Danecek et al. 2021) and used for gene model prediction in conjunction with the IPO323 protein set (Grandaubert et al. 2015) for fungal gene-model prediction using the braker software (v2.1.6, Brůna et al. 2021, --alternatives-from-evidence=false --etpmode --fungus options). Gene models for the WAI321, WAI323, WAI332 and Zt05 assemblies were predicted in the same way with braker (v3.0.8, Gabriel et al. 2024) in ETP mode (GeneMark-ETP v1.02), using the same 14 RNA-seq alignments and IPO323 proteins on the soft-masked assemblies.

### Transposon annotation

For each genome assembly, transposable elements (TEs) were annotated using a sensitive search in RepeatMasker (v4.1.5) (Smit, Hubley, and Green 2013, http://www.repeatmasker.org) (-s -norna -a) with the manually curated *Z. tritici* TE library (Baril and Croll 2023). Resultant annotations were refined following the post-processing workflow of EarlGrey v7.0.3 (earlGreyAnnotationOnly) (Baril et al. 2024). Briefly, each genome was analyzed with LTR_FINDER (v1.07) (Xu and Wang 2007) using the LTR_FINDER_parallel wrapper (Ou and Jiang 2019) to detect full-length LTR elements. Annotations were defragmented using the loose merge command in RepeatCraft (Wong and Simakov 2019). Overlapping annotations were parsed and half of each overlapping region was assigned to each of the overlapping TEs to prevent single base pairs being annotated multiple times. Final TE annotations of all 27 assemblies, made on the chromosome sequences included in the pangenome graph, are provided in the Supplementary files.

### Protein-based pangenome construction

Predicted proteins from the 27 chromosome-level assemblies were used for protein homology-based pangenome construction, keeping one protein (the first transcript) per gene. For the reference genome IPO323, the latest published gene models were used (Lapalu et al. 2025). For that we apply the Orthofinder pipeline (version 2.5.5) to delineate orthogroups based on diamond (v 2.1.8) pairwise protein alignments (Emms and Kelly 2019; Buchfink et al. 2021).

### Graph-based pangenome construction

The 27 chromosome-level assemblies were used to build a *Z. tritici* pangenome graph. Note that we only focus on the assembled chromosomes and discarded additional short scaffolds that could not be appended to chromosomes in each assembly. For Zt05, we used the public unitig assembly (GCA_002937425.1): unitigs were assigned to IPO323 chromosomes by whole-genome alignment (minimap2 -x asm5), so that some chromosomes are represented by several unitigs. In addition, when needed, for each assembly we reverse-complemented chromosomal sequences so that they match the strand in the IPO323 reference. For graph construction, we apply the minigraph-cactus pipeline (cactus v2.6.1 and minigraph v 0.20-r559, Hickey et al. 2024) using IPO323 as the reference path in the final graph (--reference IPO323 option). Minigraph added the 26 other assemblies to the graph one at a time, in order of increasing Mash distance to IPO323 (cactus default; order shown in Figure 2B and C). We output the final full and clipped graphs in gfa, odgi and gbz formats for downstream analysis (--giraffe full clip --gfa full clip --odgi full clip --gbz full clip options). Summary statistics for the full and clipped graphs were obtained from the odgi stats -S command (v0.8.3-26-gbc7742ed, Guarracino et al. 2022). Structural variants of at least 100 kb relative to IPO323 were extracted from the full graph with vg deconstruct (v1.59.0, -P IPO323 -a) and classified as insertions or deletions when the alternative and reference alleles differ in length by at least 100 kb, and as inversions when the alternative traversal visits at least 80% of the reference nodes in reverse orientation (Figure S3).

### Sequence-based pangenome analysis

To investigate structural variation and functional elements within the pangenome graph, the full graph was parsed using a modified version of the Python (v3.14) pipeline integrating pangenome graph parsing with gene and repeat annotation developed by Skiadas *et al*, 2024 (Skiadas et al. 2024). Briefly, we first parsed the GFA-formatted pangenome graph to extract structural information about genomic segments (nodes) including chromosome assignment, nodes coordinates (start and end), length and isolate coverage. Using interval trees, we next aligned annotated features of interest (CDS for genes and transposable elements for repeats) to their corresponding pangenome nodes. Overlapping features were merged to ensure accurate representation of genomic elements within the graph. Because unaligned sequence forms long nodes in the full graph, node length was partitioned per base: bases covered by a CDS were counted as coding, bases covered by a TE but no CDS as repeat, and the remaining bases as non-coding. To compare the age of TE copies among pangenome categories, each TE copy was assigned to the core, accessory or unique category holding at least 80% of its bases on its assembly path, and its Kimura divergence to the TE consensus (EarlGrey) was used as a proxy for insertion age. The graph annotation process enabled the identification of genomic regions associated with genes and transposable elements, distinguishing between core nodes (present in all 27 isolates) and accessory sequences.

### Pangenome graph genotyping

The minigraph-cactus pangenome graph was genotyped using the *giraffe* short-read mapping tool implemented in the *vg* variation graph tool (v1.59.0 “Casatico”, Sirén et al. 2021). Briefly, paired-end short reads were first trimmed using *trimmomatic* (v0.39, Bolger et al. 2014) ILLUMINACLIP:TruSeq3-PE.fa:2:30:10 LEADING:10 TRAILING:10 SLIDINGWINDOW:4:15 MINLEN:50 options. Next, we genotyped the full path-based pangenome graph (GBZ format) providing the associated distance index and minimizer index using default parameters. Note that for 8 samples, the default rescue algorithm struggled to accurately map reads (warning[vg::Watchdog]) and were therefore processed setting --rescue-algorithm none (ST99CH_28, ST99CH_3B8, ST99CH_3C4, ST99CH_3D1, ST99CH_3D7, ST99CH_3F5, ST99CH_SW39 and ST99CH_SW5). For each sample, the resulting alignment files (GAM format) were used to extract the compressed coverage packs provided the pangenome graph and a minimal mapping quality of 5 (vg pack -Q 5). Finally, we called genotypes for all snarls present in GBZ index provided a haploid genome (-d 1 -a -A -z options). To maximize variant discovery, we called genotypes using each of the 27 assemblies as reference path in the graph (all 27 assembly paths were declared as reference paths of the GBZ index with vg gbwt --set-reference). The 27 variant calls were then concatenated into a single file while allowing for overlaps and filtering duplicate records out using *bcftools concat* (v1.21, --allow-overlaps and --remove-duplicates options, Danecek et al. 2021).

### Graph-based association mapping

The concatenated variant calls were first merged using *bcftools merge* allowing for multi-allelic records (v1.21, -m all option) and further converted to bi-allelic only using *bcftools norm* (v1.21, -m -any --multi-overlaps 0 options). Before splitting, records of the same snarl called against different reference paths were collapsed into a single record, retaining IPO323 coordinates whenever the snarl is traversed by the IPO323 path. The resulting variants were then filtered based on minimal allele frequency and missing data, allowing for a minimum of 5% allele frequency and a maximum of 20% of missing data using *VCFtools* (v0.1.17, --maf 0.05 --max-missing 0.8, Danecek et al. 2011). Variants were next converted to PLINK binary format using PLINK with the following options: --const-fid 0 to assign a constant family ID, --allow-extra-chr to enable nonstandard chromosome names, --max-alleles 2 to retain bi-allelic records, and --make-bed to generate .bed, .bim, and .fam files (v2.0.0-a.6.9, Chang et al. 2015). Associations were performed with the GEMMA software using the centered relatedness matrix (-gk 1) using the implemented linear mixed model (-lmm 4) (v0.98.5, Zhou and Stephens 2012). GEMMA further excluded variants with more than 5% missing genotypes (default -miss 0.05) and replaced the remaining missing genotypes by the mean genotype; one low-coverage isolate (ST90ORE_a12_3B_13, 48% of the variants genotyped) was retained. Associations were considered significant at the 5% Bonferroni threshold (0.05 divided by the number of tested variants). Significant variants were grouped into peaks: the most significant variant defines a peak, and all significant variants within 10 kb on either side on the same chromosome are assigned to it; the procedure is repeated with the most significant remaining variant. For the single-reference comparison, variants (SNPs and short indels) of the same 145 isolates called against the IPO323 reference genome (GATK v4.1.8.1, HaplotypeCaller in haploid mode followed by joint genotyping; variants removed if QD < 5, QUAL < 1000, MQ < 20 or |ReadPosRankSum|, |MQRankSum| or |BaseQRankSum| > 2; Dutta et al. 2021) were filtered and analysed in the same way. Graph and single-reference peaks were considered shared when a peak of the same trait lay within 10 kb. Graph lead variants placed on the paths of other assemblies were positioned on IPO323 by aligning their 2-kb flanking sequences with blastn (v2.16.0, e-value < 1e-20). For each peak, we recorded the smallest *p*-value of the other approach within the peak window and the largest *r*² between the lead variant and any variant tested by the other approach (mean-imputed genotypes of the 145 isolates). For single-reference peaks without a graph peak, the graph records overlapping the lead variant on the IPO323 path (or within 10 bp for indels) were retrieved from the graph call set before filtering, to determine whether the same variant was tested, removed by the allele frequency or missing data filters, contained in a graph variant with different alleles, or absent from the graph. The proportion of phenotypic variance explained by each relatedness matrix was estimated by restricted maximum likelihood (REML), as in the GEMMA null model. To test whether graph-specific variants (no single-reference variant within 1 bp, or placed on the path of another assembly) explain additional variance, we fitted a relatedness matrix built from these variants together with the single-reference matrix and used a likelihood-ratio test, and conversely for single-reference-specific variants. The genomic prediction accuracy (GBLUP) of both relatedness matrices was compared by 10-fold cross-validation repeated 10 times.

## Data availability

The data generated in the frame of this study is available from NCBI repositories as indicated in Table S1. The four PacBio HiFi assemblies are available under BioProject PRJNA593239 (08STCH015 GCA_049393625.1; 08STCZ015 GCA_049393495.1; 08STF040 GCA_049393635.1; 09STD078 GCA_049393485.1). Previously published assemblies were obtained from NCBI and ENA (Table S1; Badet et al. 2020 under ENA PRJEB33986; IPO323 GCA_000219625.1; WAI321 GCA_019443865.1; WAI323 GCA_019443885.1; WAI332 GCA_019443905.1; Zt05 GCA_002937425.1). The RNA sequencing reads used for gene annotation are available on NCBI under the project PRJNA559981. Transposon annotations of the 27 assemblies, gene annotations of the eight assemblies annotated in this study, the pangenome graphs, and the genotypes, phenotypes and association results are available from Zenodo (https://doi.org/10.5281/zenodo.24586903).

## Competing interests

The authors declare no competing interests

**Author contributions**:

TB and DC conceived the study, analyzed data and wrote the manuscript. OG performed experiments. DC supervised the work and acquired funding.

