## Supplementary Figures for "An expansive graph-based pangenome of the fungal wheat pathogen *Zymoseptoria tritici*"

**Figure S1** – Structural variant counts relative to IPO323

**Figure S2** – Core, accessory and unique sequence in each assembly

**Figure S3** – Structural variants of at least 100 kb in the pangenome graph

**Figure S4** – Genotyping of the 145-isolate population with the pangenome graph

**Figure S5** – Graph-based and single-reference association mapping compared

**Figure S6** – Divergence of TE copies by graph category

Supplementary Tables S1–S4 are provided as sheets of Supplementary_Tables.xlsx.

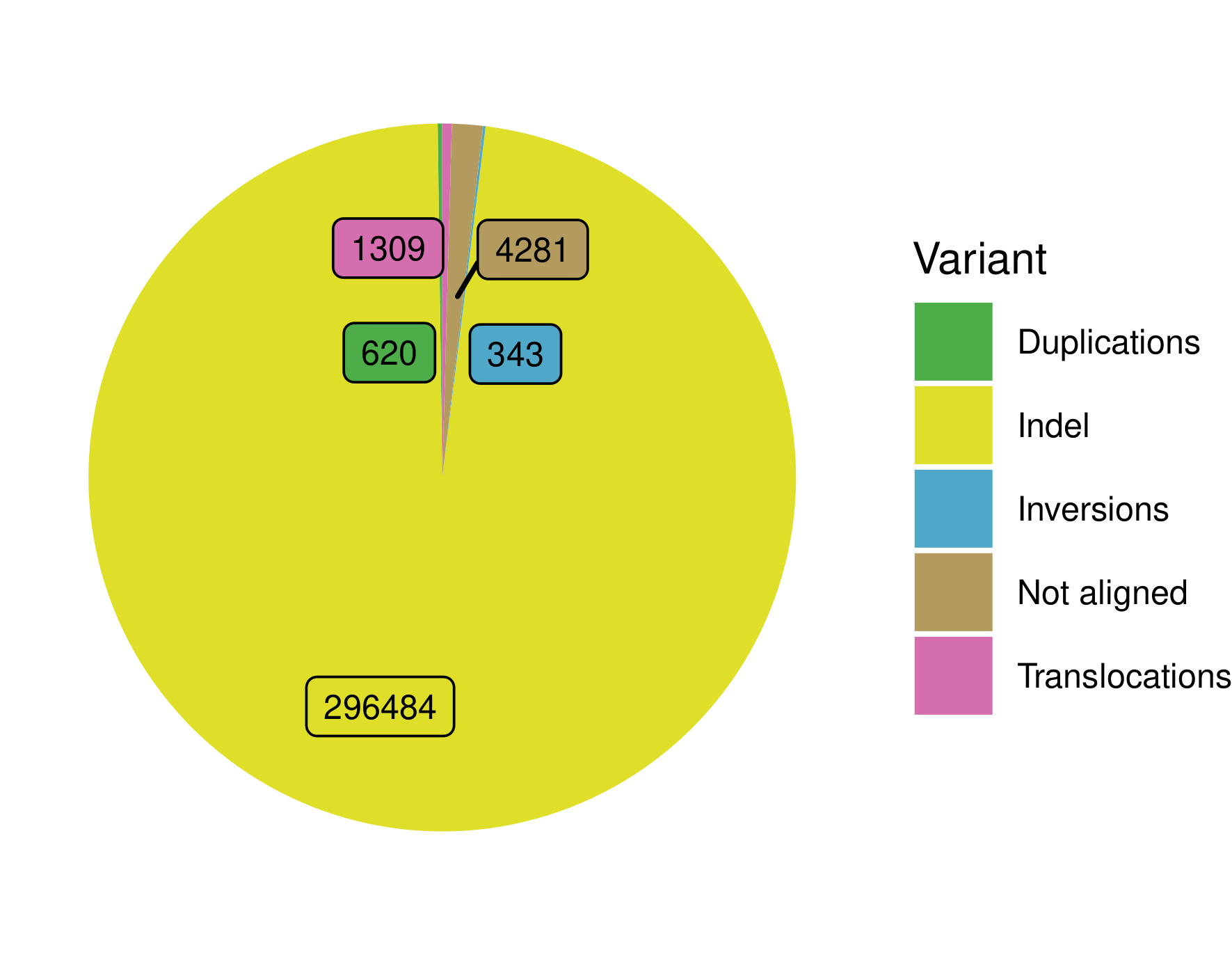

**Figure S1** – Number of structural variants identified with SyRI on the 13 core chromosomes of 26 genome assemblies relative to the IPO323 reference, summed over all assemblies. Duplications include duplications and copy gains of the query assembly; indels include insertions, deletions and copy losses; not aligned refers to query sequence that could not be aligned to IPO323. SNPs, tandem repeats and highly diverged regions are not shown. Counts and lengths per assembly are given in Table S2, and Figure 1C shows the cumulative length per assembly.

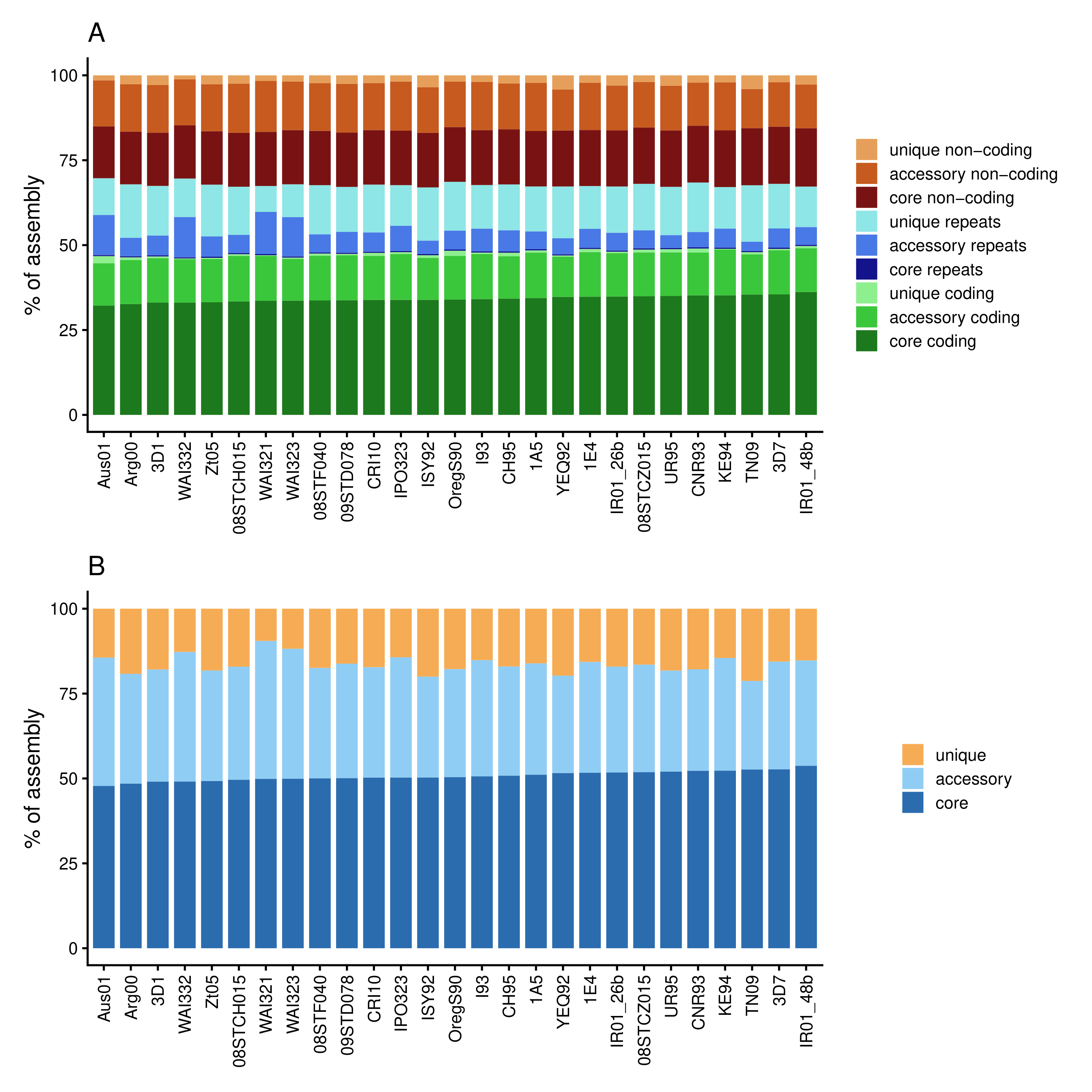

**Figure S2** – Composition of each genome assembly by pangenome category in the full pangenome graph. A. Percentage of each assembly that is core (present in all 27 assemblies), accessory (2 to 26 assemblies) or unique (one assembly) sequence, partitioned into coding, repeat and non-coding sequence. Within each graph node, bases covered by a coding sequence count as coding, bases covered by a transposable element but no coding sequence count as repeat, and the remaining bases count as non-coding. B. Percentage of each assembly that is core, accessory or unique sequence. Assemblies are ordered by decreasing length. Figure 2F shows the same partition in Mb.

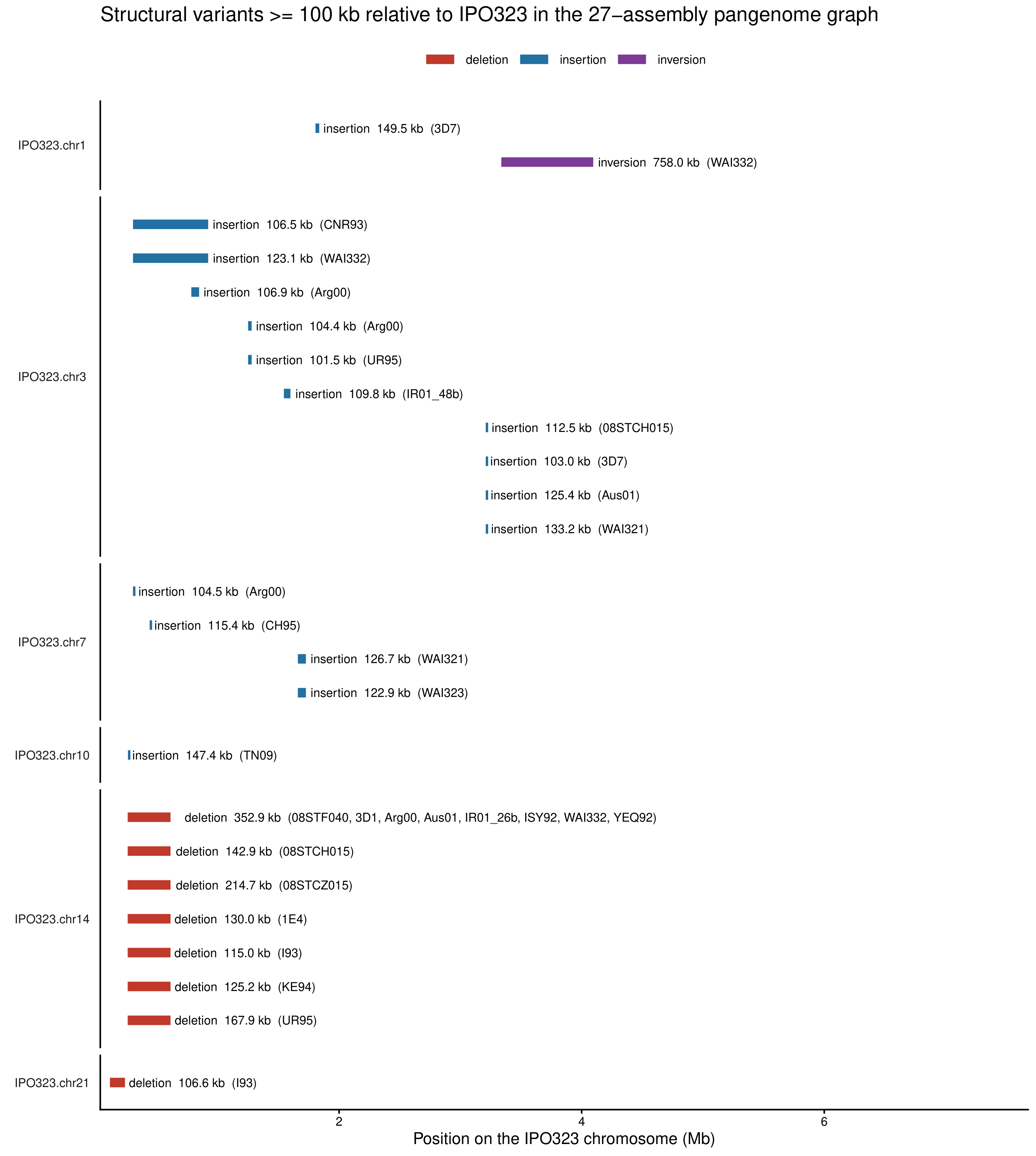

**Figure S3** – Structural variants of at least 100 kb relative to IPO323 in the full pangenome graph, obtained with vg deconstruct along the IPO323 path: 13 sites, of which 10 are insertions, 2 deletions and 1 an inversion. Each bar spans the IPO323 reference allele of a site, and each row is one alternative allele, labelled with its type, size and carrier assemblies. Insertions and deletions differ in length from the reference allele by at least 100 kb (size: length difference); the inversion traverses at least 80% of the reference nodes in reverse orientation (size: length of the reference allele). A site nested within a larger reported site with the same carriers is shown once.

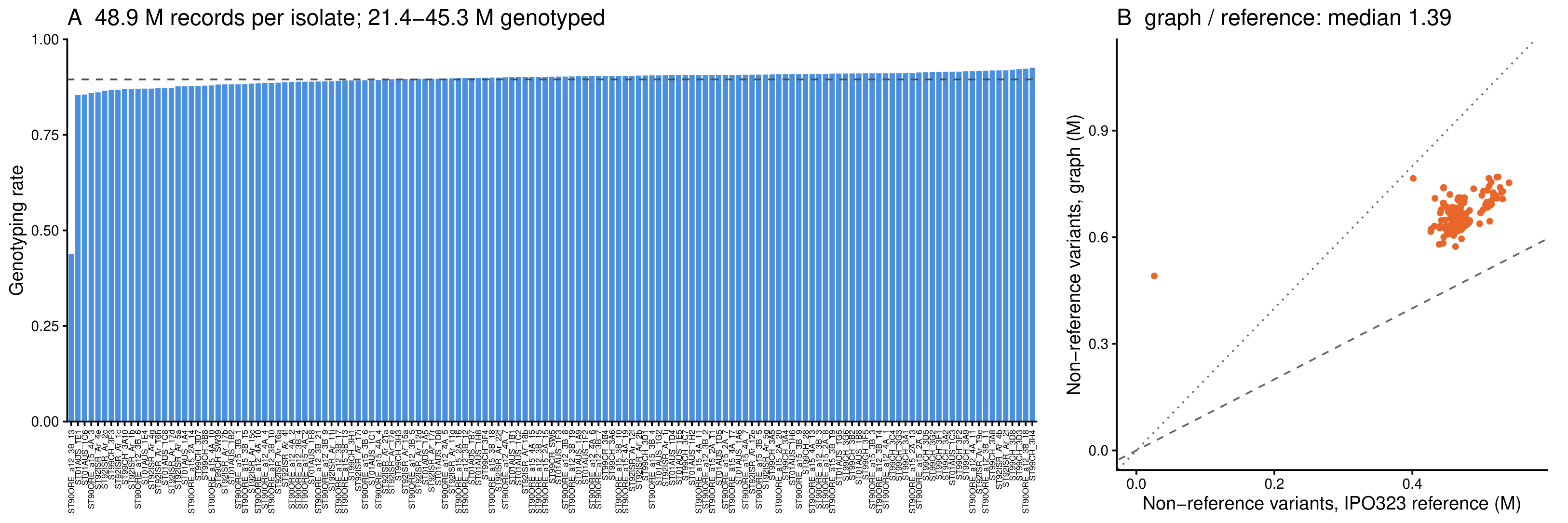

**Figure S4** – Genotyping of the 145-isolate population with the pangenome graph. A. Genotyping rate of each isolate: the proportion of the 48.9 million records of its vg call output (one record per snarl and reference path, with calls against each of the 27 assembly paths) that received a genotype. Isolates are ordered by increasing rate, and the dashed line shows the mean (0.90). The isolate with the lowest rate (ST90ORE_a12_3B_13, 21.4 million genotyped records) has low sequencing coverage. B. Number of non-reference variants per isolate (millions) with the graph (one record per snarl, before allele frequency and missingness filters) and with the IPO323 single-reference GATK call set (Dutta et al. 2021, doi:10.1038/s41396-020-00859-w). Dashed line: equal numbers; dotted line: twice as many variants with the graph. The isolate on the far left is ST90ORE_a12_3B_13. The median ratio of graph to reference variants is 1.39 (1.24 to 1.91 for the other 144 isolates).

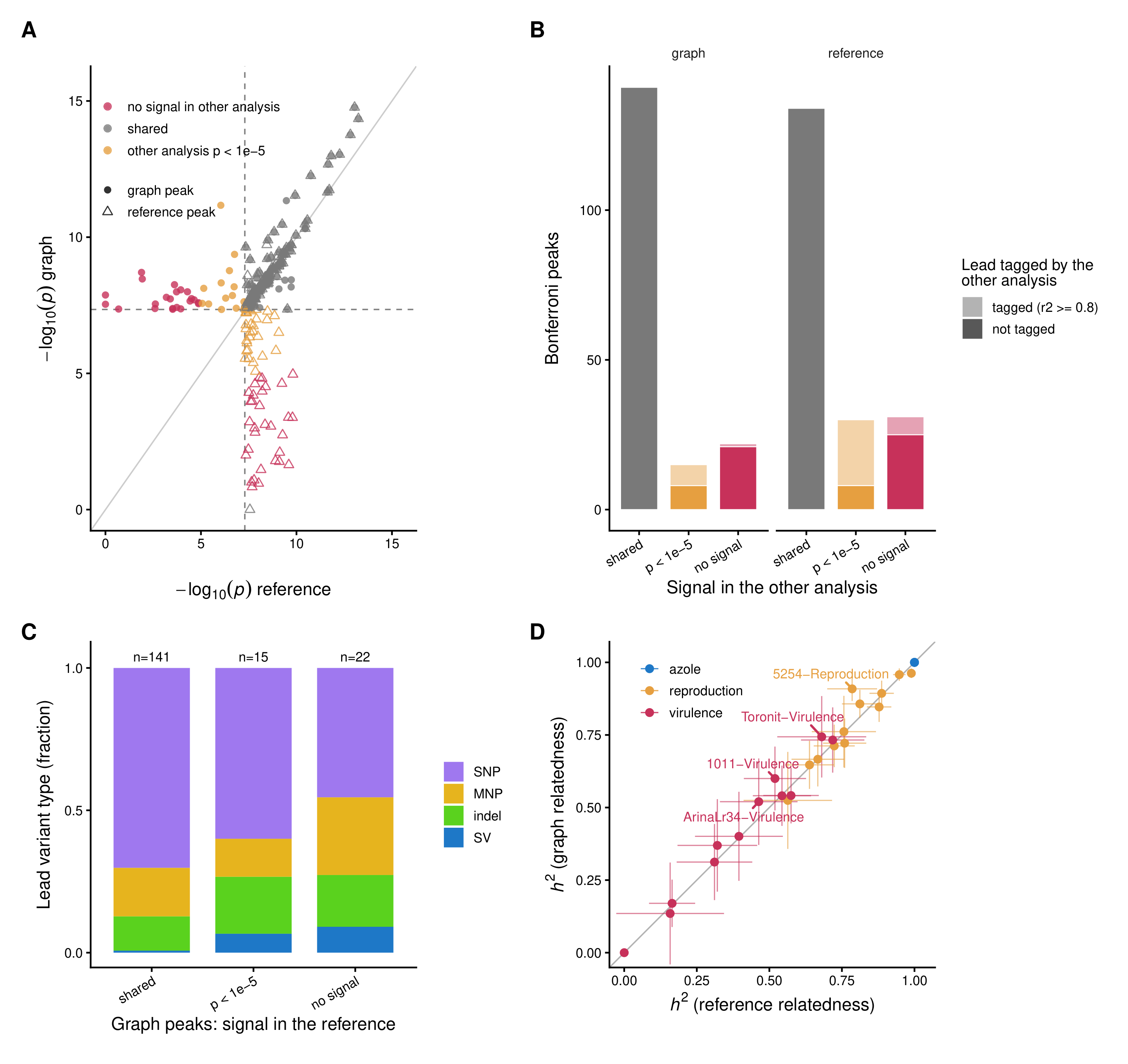

**Figure S5** – Comparison of association mapping with graph-based and IPO323 single-reference variants. A. For each Bonferroni-significant peak of either analysis (lead variant ± 10 kb), the smallest *p*-value of the graph-based (y) and of the reference-based (x) analysis within 10 kb of the peak. Circles: graph peaks; triangles: reference peaks. Colours show the support in the other analysis: a significant peak for the same trait (shared), a sub-threshold signal (*p* < 10^−5^) or no signal. Graph peaks on the path of another assembly are placed on IPO323 by BLAST of the 2-kb sequences flanking the lead variant. Loci where the other analysis tested no variant are plotted at *p* = 1. Dashed lines: Bonferroni thresholds; grey line: identity. B. Number of peaks per analysis and class. Light shading: the lead variant is tagged (*r*^2^ ≥ 0.8) by a variant of the other analysis. C. Lead variant type of the graph peaks per class (n, number of peaks). D. Proportion of phenotypic variance explained by genome-wide relatedness (REML *h*^2^, equal to the GEMMA PVE) for the 28 traits, with the relatedness matrix of the reference-based (x) and of the graph-based (y) variants, ± 1 SE. Traits whose estimates differ by at least 0.05 are labelled. Values per peak are given in Table S3 and per trait in Table S4.

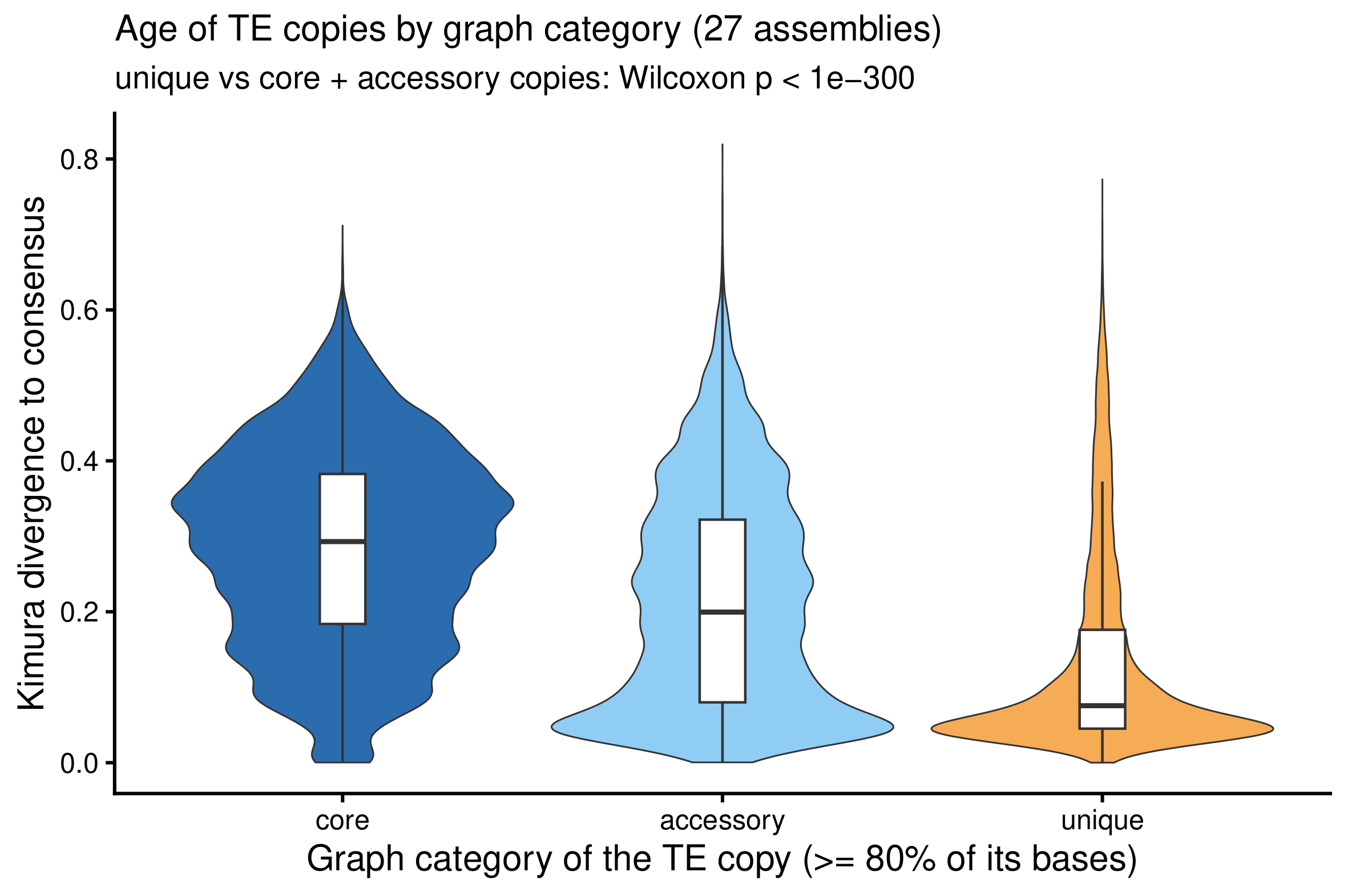

**Figure S6** – Divergence of transposable element (TE) copies from their consensus sequence, a proxy for insertion age, by pangenome graph category. Each TE copy annotated in the 27 assemblies was assigned to the category (core, accessory or unique) holding at least 80% of its bases: 20,831 core, 67,438 accessory and 58,587 unique copies; the 7,756 copies without such a category are not shown. Divergence is the Kimura distance to the consensus reported by EarlGrey. Median divergence is 0.29 for core, 0.20 for accessory and 0.076 for unique copies; unique copies are less diverged than core and accessory copies (Wilcoxon rank-sum test, *p* < 10^−300^). Violins are scaled to the same width; boxes show the median and interquartile range, and whiskers extend to 1.5 times the interquartile range.
